# SNPeBoT2: Structure-Based Learning Enables Proteome-Wide Prediction of SNP Effects on Transcription Factor Binding and Links Regulatory Variants to Disease

**DOI:** 10.64898/2026.12.05.771559

**Authors:** Patrick Gohl, Baldomero Oliva

**Affiliations:** Structural Bioinformatics Lab (GRIB-IMIM). Department of Medicine and Life Sciences, (SBI-GRIB), Universitat Pompeu Fabra, Barcelona 08005, Catalonia, Spain

## Abstract

**Motivation:** Identifying the functional impact of non-coding genetic variants remains a major challenge in human genetics. A substantial fraction of disease-associated SNPs are thought to exert their effects by altering transcription factor (TF) binding and consequently gene regulation. Although numerous computational methods have been developed to predict these effects, their accuracy and applicability remain limited. Previously we have published a model predicting effects of SNPs on TF-DNA binding, however, its applicability depended on the availability of Protein Binding Microarray (PBM) data, restricting its use to a subset of TFs. Here, we present SNPeBoT2, a new framework designed to overcome this limitation and enable genome-wide assessment of regulatory variants across virtually all TFs. Beyond predicting TF-binding alterations, SNPeBoT2 provides a direct framework for linking regulatory variants to disease-associated mechanisms, substantially expanding the scope and translational relevance of the original method.

**Results:** The SNPeBoT2 baseline model compares favorably with benchmark tools tested in terms of Allele Specific Binding (ASB) recall rate while maintaining a competitive, if not the best, accuracy. Our family specific models were able to improve upon the baseline model when tested on holdout data, and provide an estimate of the amount of extra training data necessary for desirable performance in transfer learning applications. Additionally we show how SNPeBoT2 is used to filter out predicted disease relevant SNPs from an example set of 15.

*Availability and Implementation:* Web server located at https://snpebot2.upf.edu and a standalone locally installable package freely available at https://github.com/structuralbioinformatics/SNPeBoT2 Zenodo: doi:10.5281/zenodo.20719064 Contact

## Introduction

Gene expression is regulated through complex interactions between TFs and regulatory DNA elements. TFs bind sequence-specific regions of DNA and act in concert with enhancers, silencers, and insulators to modulate the expression of target genes. The spatial and temporal activity of TFs contributes substantially to the differential gene expression patterns observed across developmental stages (Lettice et al., 2014), throughout the cell cycle (Engeland, 2022), and between distinct cell types (Gertz et al., 2013).

Single nucleotide polymorphisms (SNPs) occurring within TF binding sites can alter TF–DNA binding affinity, resulting in either increased or decreased TF occupancy. Such ASB events can subsequently affect gene expression and have been implicated in numerous human diseases and phenotypic traits (Cavalli et al., 2016; Rheinbay et al., 2020). Consequently, the identification and prediction of ASBs have become important objectives in the interpretation of regulatory variation and the prioritization of candidate variants identified through genome-wide association studies (GWAS).

A variety of computational approaches have been developed to predict the effects of genetic variants on TF binding, including motif-based methods (Coetzee et al., 2015; Nishizaki et al., 2020; Zuo et al., 2015) and more recent deep-learning frameworks (Zhou et al., 2023).

These tools provide valuable insights into the functional consequences of non-coding genetic variation and have become important components of modern regulatory genomics analyses. In a recent study, we introduced SNPeBoT (Gohl & Oliva, 2025), an ASB predictor that achieved improved prediction accuracy and ASB detection rates relative to existing benchmark tools. However, SNPeBoT relied on PBM data, restricting its applicability to TFs for which such experimental data were available.

Recent advances in TF structure prediction have led to the rapid generation of large-scale structural datasets (Abramson et al., 2024; Varadi et al., 2022). The pace of structural data generation now substantially exceeds that of experimental characterization (Akdel et al., 2022). This is creating an opportunity for predictive models that leverage structural information rather than relying exclusively on experimentally derived binding data (Mitra et al., 2024; Y. Zhang et al., 2025). Consequently, methods dependent upon experimental resources alone may fail to fully exploit the growing availability of structural information.

To address these limitations and capitalize on advances in structural bioinformatics, we developed SNPeBoT2. Unlike its predecessor, SNPeBoT2 relies on statistical potential scores generated using ModCRElib (Gohl et al., 2026) to predict ASB, and can further analyse the etiological relevance of those ASB events. In conjunction with ModCRElib, the only inputs required are the reference and alternate DNA sequences and the amino acid sequence of the target TF. This design removes the dependence on PBM data while substantially broadening the range of TFs that can be analyzed.

We demonstrate that SNPeBoT2 extends the applicability of SNPeBoT while maintaining predictive performance despite eliminating the requirement for experimental binding data. Furthermore, we show that SNPeBoT2 can be adapted through transfer learning to generate TF family-specific models. These specialized models achieve improved performance on family-specific datasets and retain predictive capability when applied to ASB data derived from experimental platforms different from those used during the original model training, highlighting the robustness and generalizability of the framework.

In addition to ASB prediction, SNPeBoT2 provides a framework for prioritizing regulatory variants with potential disease relevance. By integrating TF binding perturbation predictions with curated regulatory and disease-association resources, the framework facilitates the identification of candidate variants that may contribute to disease etiology. We evaluate the individual components of this pipeline and demonstrate that its underlying predictions are sufficiently reliable to support downstream variant prioritization.

To maximize accessibility, SNPeBoT2 is available both as an online web server and as a standalone package on GitHub, enabling its use in both exploratory analyses and large-scale genomic studies.

## Methods

### 1) Implementation

SNPeBoT2 is available both as a standalone package as well as through a web server. The Web server provides ease of use but is limited in throughput. If the user requires large amounts of data to be processed we recommend that the standalone application be installed locally. Either tool provides a two step analysis pipeline. An ASB predictor to evaluate the effect of SNP on TF binding and a disease association predictor to filter SNPs based on predicted probability of effecting phenotypic outcomes.

### 2) ASB predictor

#### 2.1) Data preprocessing

The ASB predictor within SNPeBoT2 is the analog to the model generated for its predecessor SNPeBoT. Where the previous predictor relied on PBM data for input feature generation, SNPeBoT2 makes use of statistical potential scores generated by ModCRElib. To generate this data, ASB events were retrieved from chip-seq experiments compiled in ADASTRA (Abramov et al., 2021). 8647 ASB datapoints for TFs without PBM data were added to the 18211 ASB events with available PBM information. ASBs were sorted by TF family affiliation and training and test data was filtered to ensure equal representation of all 24 included families within either data set. Furthermore, it was ensured that no ASB shared a TF sequence identity greater than 70% between train and test set, or, that being the case, that the Levenshtein distance between DNA sequences included in the score generation was not less than 2. This resulted in a training set size of 8233, validation set size of 915, and a test set size of 9409. Structural models of each TF in the database were generated. Additionally, a separate test set of 8400 data points replicating the test ASBs from the SNPeBoT paper was prepared. Training and validation sets were then processed to allow for dual binary prediction. First change vs no change data sets were generated by aggregating all gain and loss classifications into a single “change” category. Then a gain vs loss set was prepared where all no change classifications were removed. To compile a separate ASB dataset for our transfer learning framework SNP-SELEX data was retrieved from GVATdb (Yan et al., 2021) and ASBs of the 10 most represented TF families were selected as data for the remaining families was too scarce to allow for model transfer learning.

#### 2.2) Input generation

The full set of ASB has a total of 153 unique TFs. For each unique TF included in this set a structural model of its interaction with a double stranded DNA fragment was generated with ModCRElib where possible and with AlphaFold2 (Yang et al., 2023) where not. Using the ModCRElib pipeline as outlined in (Gohl et al., 2026) statistical potential scores were generated for 8 instances of a sliding window along the DNA binding sequence, covering the mutated nucleotide. These scores were arranged sequentially as produced by the sliding window and the difference at each position was calculated between reference and alternate sequence for 7 scoring potentials, as reported in ModCRE (Fornes et al., 2024). This resulted in 56 input features per ASB datapoint.

#### 2.3) General Model Architecture

The predictive framework comprised two independently trained one-dimensional convolutional neural networks (CNN)s arranged hierarchically to perform triple-class classification of TF binding alterations (gain, loss, or no change). The problem was decomposed into two binary tasks: Change vs. No Change (CN) and Gain vs. Loss (GL). Input features consisted of 56 statistical potential difference scores between wildtype and mutant sequences. Data were split 90:10 (training/validation) with a fixed random seed; the GL classifier was trained exclusively on binding-altered samples, while the CN classifier used the full dataset with binarised labels.

Each CNN accepted input tensors of shape (56, 1) and comprised two sequential convolutional blocks followed by fully connected layers. Each block applied a 1D convolution (32–128 filters; kernel size 2, 3, or 5), batch normalisation, max pooling, and dropout. Flattened feature maps were passed to a dense layer (32–128 units, ReLU) with an additional dropout layer before the sigmoid output neuron. Hyperparameters — filter count, kernel size, dense layer width, dropout rate, learning rate, and focal loss parameters — were optimised via Bayesian optimisation using Keras Tuner (Chollet & others, 2015) over 100 trials.

Class imbalance was addressed using balanced class weights. The GL classifier additionally incorporated optional focal loss (Lin et al., 2017) with tunable α and γ parameters. Both models were trained with AdamW (Loshchilov & Hutter, 2019) at learning rates drawn from {10⁻³, 5×10⁻⁴, 10⁻⁴}, with early stopping and best-weight restoration, and adaptive learning rate reduction on validation loss plateau.

During inference, the CN model first determined whether a variant altered binding; variants predicted as unchanged were assigned to No Change, while altered variants were passed to the GL model for gain/loss classification. This hierarchical decomposition reduces a complex multi-class problem into biologically interpretable binary subtasks while preserving flexibility for threshold optimization and transfer learning.

#### 2.4) Benchmarking ASB prediction

We tested the performance of SNPeBoT2 against its predecessor (SNPeBot) as well as motifbreakR (Coetzee et al., 2015) and atSNP (Zuo et al., 2015). First we applied the predictions to the dataset of TFs with known PBM data from the Cis-BP database (Weirauch et al., 2014) (ie. TFs for which the SNPeBoT method may be applied). To test how well SNPeBoT2 can extend upon the coverage of its predecessor we applied it to a second dataset that contained TFs for which there were no PBM derived E-scores available (as mentioned in section 2.1). Performance metrics for both tests included 1vsRest prediction accuracy for all classes as well as the macro averaged accuracy and the ASB recall rate. To further demonstrate the potential increase in applicability for SNPeBoT we then retrieved PBM, PWM and amino acid sequence data numbers from CisBP, UniProbe (Hume et al., 2015), JASPAR (Ovek Baydar et al., 2026), and AnimalTFDB (Shen et al., 2023). We compared the number of TFs that can have ASBs predicted using each data type.

#### 2.5) Transfer Learning and Family specific model generation

A transfer learning framework was applied to SNP-SELEX data from GVATdb (Yan et al., 2021) to generate TF family-specific predictive models which covered the 10 most represented TF families.

The framework adapted the general TF binding model as outlined in section 2.3 to TF-specific datasets while retaining generalised sequence-feature representations. As in the general model, a hierarchical dual-CNN strategy was employed: (i) a Gain vs. Loss classifier predicting the direction of binding change and (ii) a Change vs. No Change classifier detecting whether binding affinity was altered. Pretrained benchmark CNNs were converted into feature extractors by removing final classification layers; all convolutional layers were frozen to preserve generalised representations while the last two layers remained trainable. Task-specific dense layers were appended and fine-tuned using the Adam optimiser with early stopping on validation loss.

To address class imbalance, minority gain and loss classes were upsampled via bootstrap resampling and the majority no-change class was downsampled to produce a balanced training distribution. Validation and test sets were balanced independently. Task-specific datasets were maintained by excluding no-change variants from directional classification and collapsing gain/loss variants into a unified change category for binary effect prediction. Final triple-class predictions were generated as described for the general model.

Model performance was compared with respect to the general model using confusion matrices and per-class precision, recall, and F1-score. To assess the benefit of transfer learning, both base and transfer learning models were tested on TF family-specific data subsets for each of the 10 families, with accuracy and training data availability recorded. Final models were serialised for downstream prediction tasks.

### 3) Disease association predictor

#### 3.1) Association filter framework

The disease association prioritization framework serves as a downstream interpretation pipeline for variants predicted by SNPeBoT2 to alter TF binding (Figure 1). Rather than predicting pathogenicity directly, it identifies biologically plausible links between regulatory SNPs, transcriptional regulation, and disease-associated genes by integrating TF–target interaction data, enhancer–gene annotations, genomic proximity, and curated gene–disease associations.

**Figure 1:**
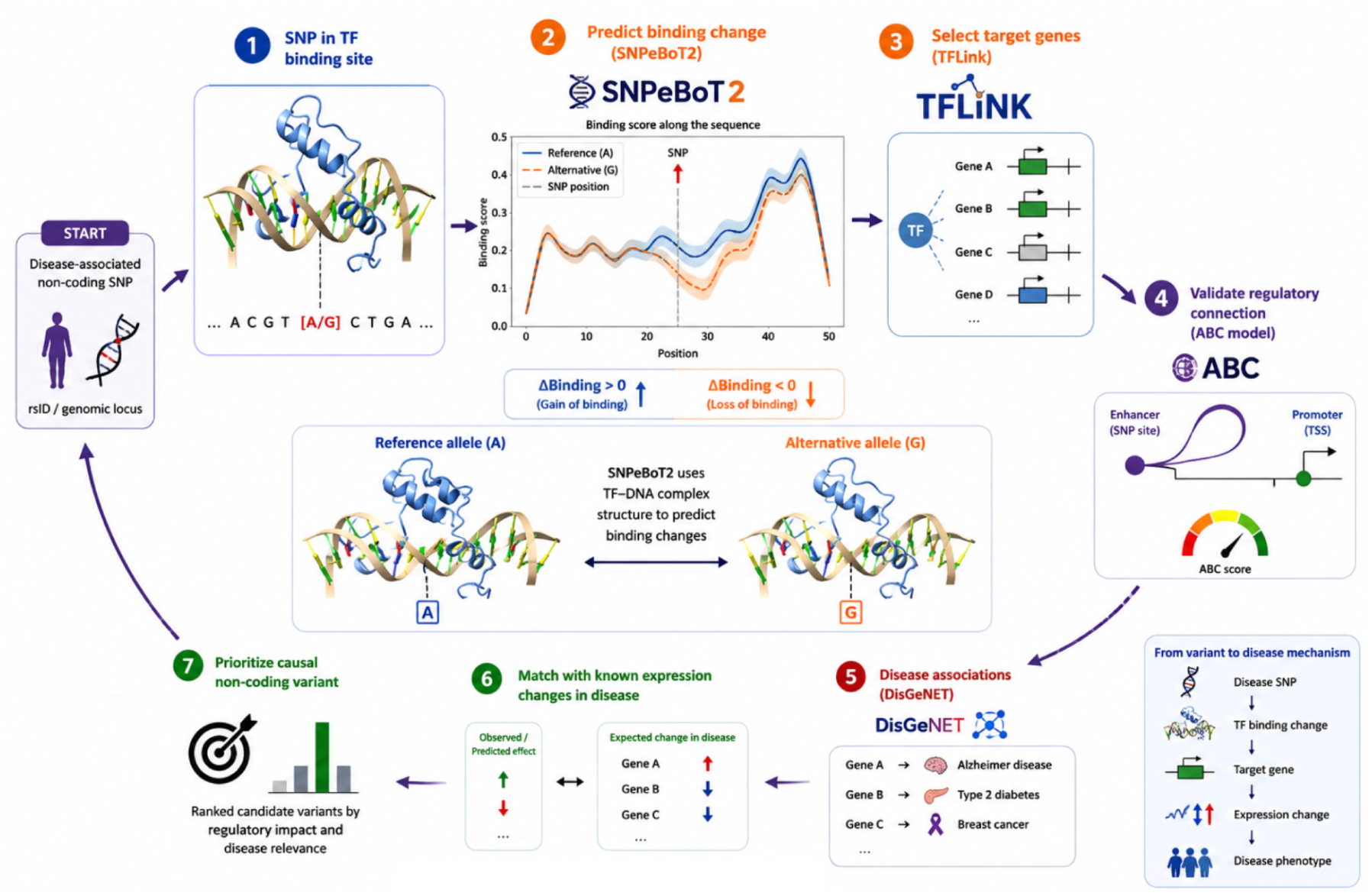
Workflow of the Disease-SNP association relevance filter. Starting from a disease-associated (or putative disease-associated) non-coding SNP, the pipeline progressively reconstructs the molecular mechanism linking the variant to the disease phenotype. (1) A candidate SNP located within the binding site of a TF is identified. (2) SNPeBoT2 predicts the effect of the SNP on TF–DNA binding. (3) TFLink is then used to identify experimentally supported target genes regulated by the affected TF in the vicinity of the SNP. (4) The ABC model evaluates whether the SNP resides within a functional enhancer of target genes. (5) DisGeNET is subsequently queried to retrieve diseases associated with altered expression of the identified target genes. (6) Binary scores for prediction results are tallied. (7) Finally, variants are prioritized according to the strength of the accumulated evidence supporting their causal role in disease.

For each input SNP (defined by chromosomal position, TF identity, and predicted binding effect), genes within a ±500 kb window were retrieved via the Ensembl REST API (Yates et al., 2015). TF–target relationships were evaluated using TFLink (Liska et al., 2022), matching the queried TF by UniProt identifier (The UniProt Consortium et al., 2025) and gene-name to retrieve known downstream targets; only genes overlapping both the genomic window and the TF’s known targets were retained. In parallel, enhancer-mediated interactions were assessed using precomputed Activity-by-Contact (ABC) model predictions (Fulco et al., 2019); SNPs overlapping ABC enhancer regions linked to candidate genes were annotated as putative regulatory events and assigned a binary regulatory score defined as regulator (1) and not regulator (0). Disease relevance was established by querying DISGENET (Piñero et al., 2026) for curated gene–disease associations, extracting disease identifiers and supporting PubMed references for each candidate target gene.

Candidate associations were ranked using a composite “completeness score” (completeness score = b+e+p+d) incorporating: (b) predicted binding direction (gain or loss), (e) ABC enhancer support, (p) genomic proximity to the associated gene, and (d) DISGENET disease annotation. Variants with converging functional, regulatory, and disease evidence were prioritized, providing a biologically interpretable strategy for connecting allele-specific TF binding predictions to potential disease mechanisms. We tested the ability of the ABC model to classify the SNP as a regulator/non-regulator of a gene (see details in supplementary).

#### 3.2) Evaluating association predictions

To evaluate the ability of the disease association prioritization framework we retrieved known associations between regulatory rsIDs and diseases from the NHGRI-EBI GWAS Catalog REST API (Cerezo et al., 2025). Disease terms were mapped to Experimental Factor Ontology (EFO) traits (Malone et al., 2010) and used to query GWAS records for matches including child traits. Associations passing a genome-wide significance threshold (P ≤ 5 × 10⁻⁸) had their corresponding rsID, reported disease/phenotype and mapped target gene(s) recorded. Records lacking any of the three recorded elements were discarded. Ensembl regulatory annotations were then checked to identify variants overlapping promoter or enhancer regions. All passing rsIDs were then linked to binding TFs with ASB evidence from AdAstra or predicted binding effects derived from JASPAR CORE transcription factor motif models.

A selection of the most abundant TFs occurring in the association list, while maintaining a diverse selection with respect to the TF families, was then run through the SNPeBoT2 effect and association prediction pipeline. Resulting disease association predicted terms along with their rsID correspondent known associations were mapped to MONDO (Vasilevsky et al., 2026), EFO, HPO (Gargano et al., 2024), and CL (Tan et al., 2026) ontologies. Exact matches between predicted and known terms as well as cases where predicted terms occurred anywhere within the ontology hierarchy of the known term were recorded.

To evaluate the biological relationships between predicted and known diseases beyond ontological matches we submitted known and predicted associations along with a standardized prompt to ChatGPT (OpenAI, 2026), Claude (Anthropic, 2026), Gemini (Google, 2026), and DeepSeek (DeepSeek, 2026) for evaluation. Models were asked to score the relationship of predicted and known terms between 0 (no relationship) and 100 (exact term match) and justify their scoring. Results were logged and compared to the ontology based evaluation.

### 4) Usage

Within the web server a user may either run a SNP effect prediction and run an association analysis with the results or proceed directly to the association analysis with previous prediction results. In either case, in the results/job page they will be able to select to run the association analysis for individual SNPs and subsequently conduct an enrichment analysis. An enrichment analysis is performed through the web server on GO terms (Ashburner et al., 2000) of all association results yielding a completeness score at the user selected threshold. In the stand alone (github) implementation the user will have to execute the RunAssoc.sh script (Supplementary Table 1) with the relevant arguments in order to receive association data.

As a usage example the SNPeBoT2 web server was used to run the full prediction and filtration pipeline. 10 SNPs were selected for a prediction on their effect on the binding of the TF SPI1. First a model of SPI1 interacting with DNA was generated using ModCRElib and inputted to the SNPeBoT2 web server along with the SNP input file containing information for all 10 rsIDs. The template ID-code (8eo4) in pdb (wwPDB consortium et al., 2019) used in the model was also supplied along with the SNP input file containing all 10 SNPs to be tested. First the SNPeBoT2 ASB prediction was run and when that finished each SNP that yielded either a gain or loss prediction was submitted for a disease association analysis. The SNPeBoT2 enrichment analysis was run on all associations and all disease terms with an enrichment adjusted p < 0.05 were compiled for each rsID. Significant terms were compared to known GWAS associations.

Once the job has completed on the server, the option will appear on the “Results” page to download the resulting association file or ASB prediction file. This association file will be the same as the one generated in the standalone version, labeled with an automatically generated jobID and stored in the Output_{jobID}/associations folder that will be generated after running the RunAssoc.sh script. The columns of the association file contain information on the target gene, the SNPeBoT2 prediction, regulator status, and gene distance to regulator and are sorted by completeness score. For further details see the supplementary information.

## Results and Discussion

### 1) ASB predictor

#### 1.1) Hyperparameter Tuning

Bayesian hyperparameter optimisation was performed independently for the two binary CNN classifiers in the SNPeBoT2 framework: a Change vs. No Change (CN) classifier distinguishing binding-altering SNPs from neutral variants, and a Gain vs. Loss (GL) classifier predicting directionality. Both models operated on 56-dimensional differential feature vectors and were optimised over convolutional filter sizes, kernel widths, dropout rates, dense layer dimensions, learning rates, and focal loss parameters (see Supplementary Figure 7).

The optimal CN architecture comprised two sequential convolutional blocks of 128 filters each, followed by batch normalisation, max pooling, and dropout. The flattened output yielded a 1,792-dimensional representation connected to a 128-neuron dense layer before sigmoid classification, totalling 841,093 parameters (280,193 trainable). The relatively high capacity of this model suggests that discriminating functional binding perturbations from neutral variants requires substantial hierarchical feature extraction.

The optimal GL architecture shared the same overall design but was markedly smaller: the second convolutional block was reduced to 32 filters, yielding a 448-dimensional flattened representation and totalling 199,909 parameters (66,529 trainable). This reduced complexity suggests that predicting directionality, once a binding alteration is established, is an intrinsically simpler classification task.

Both models employed AdamW optimisation, dropout regularisation, batch normalisation, and sigmoid output layers, and were subsequently incorporated into the transfer learning framework for TF family-specific fine-tuning. Together, these results support the hierarchical structure of SNPeBoT2, with binding alteration status requiring substantially greater representational capacity than directionality prediction.

#### 1.2) Benchmarking ASB prediction

SNPeBoT2 was evaluated on the ASB benchmark dataset previously used to assess SNPeBoT, MotifbreakR, atSNP, and PWM-based predictions (Gohl & Oliva, 2025). On the PBM-supported dataset, SNPeBoT2 correctly classified 43% of gain, 55% of loss, and 66% of no-change events (Figure 2). Most errors occurred between gain and loss categories; few gain or loss events were misclassified as no-change, and only 13% and 20% of true no-change variants were assigned to gain and loss, respectively. SNPeBoT2 achieved the highest ASB recall among all evaluated methods, with a modest reduction in macro-averaged accuracy relative to the best SNPeBoT configurations, remaining competitive across thresholds.

**Figure 2:**
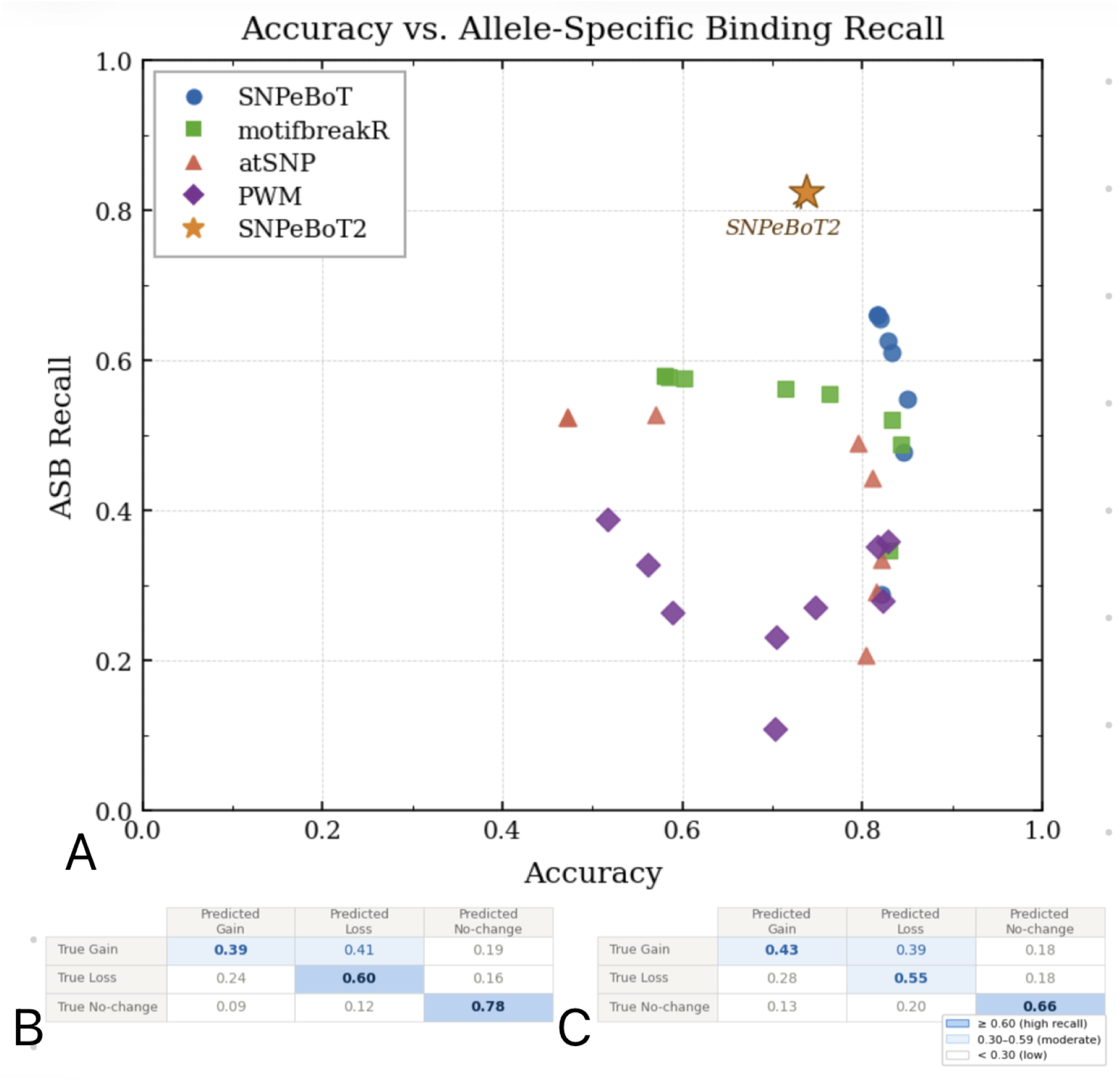
Performance of the SNPeBoT2 ASB predictor on various different benchmarks. a) a scatterplot showing macro averaged 3 class prediction accuracy on the x axis and the ASB recall rate on the y axis. Plotted are the performances of the Benchmarking tools as shown in the SNPeBoT paper and SNPeBot itself at several different thresholds. To compare, the performance of SNPeBoT2 is plotted as well. C) A normalized confusion matrix of the predictive performance of SNPeBoT2 on the test data from the SNPeBoT paper. This data had PBM E-scores associated with every TF tested. B) a normalized confusion matrix of SNPeBoT2 predictive performance on test data that did not have PBM data associated with any TF included in the dataset.

SNPeBoT2 was additionally evaluated on a benchmark subset involving TFs lacking PBM data — variants inaccessible to the original SNPeBoT framework. Per-class recall was 39% (gain), 60% (loss), and 78% (no-change), with the same error profile as the PBM-supported benchmark: errors concentrated between gain and loss, with few variants misclassified as no-change (19% of gain events, 16% of loss events) and few no-change variants misclassified as gain or loss (9% and 12%, respectively). The improved no-change recall (66% → 78%) alongside comparable gain/loss performance indicates that SNPeBoT2 retains its ability to distinguish functional binding alterations from neutral variants without TF-specific PBM data.

To quantify the expanded coverage of SNPeBoT2, CisBP, UniProbe, JASPAR, and AnimalTFDB were queried for PBM, PWM, and amino acid sequence availability. CisBP provided the largest resource across all three categories (4,989 PBM profiles; 169,272 PWMs; 392,333 TF sequences), with UniProbe contributing 726 PBM profiles, JASPAR 3,654 PWMs, and AnimalTFDB 270,000 TF sequences. Based on these figures, SNPeBoT2 more than doubles the number of TFs accessible for ASB prediction.

Collectively, these results confirm that SNPeBoT2 successfully broadens the applicability of SNPeBoT to TFs lacking experimental PBM profiles while maintaining strong and consistent predictive performance.

#### 1.3) Transfer Learning

To assess SNPeBoT2’s applicability to ASB data from alternative sources, transfer learning models were generated for 10 TF families using SNP-SELEX-derived ASB data and evaluated on independent family-specific test sets. Performance was measured as macro-averaged accuracy and compared against the original general SNPeBoT2 model. Macro-averaged accuracy and transfer learning improvement over the base model were both plotted as a function of available training data (Figure 3).

**Figure 3:**
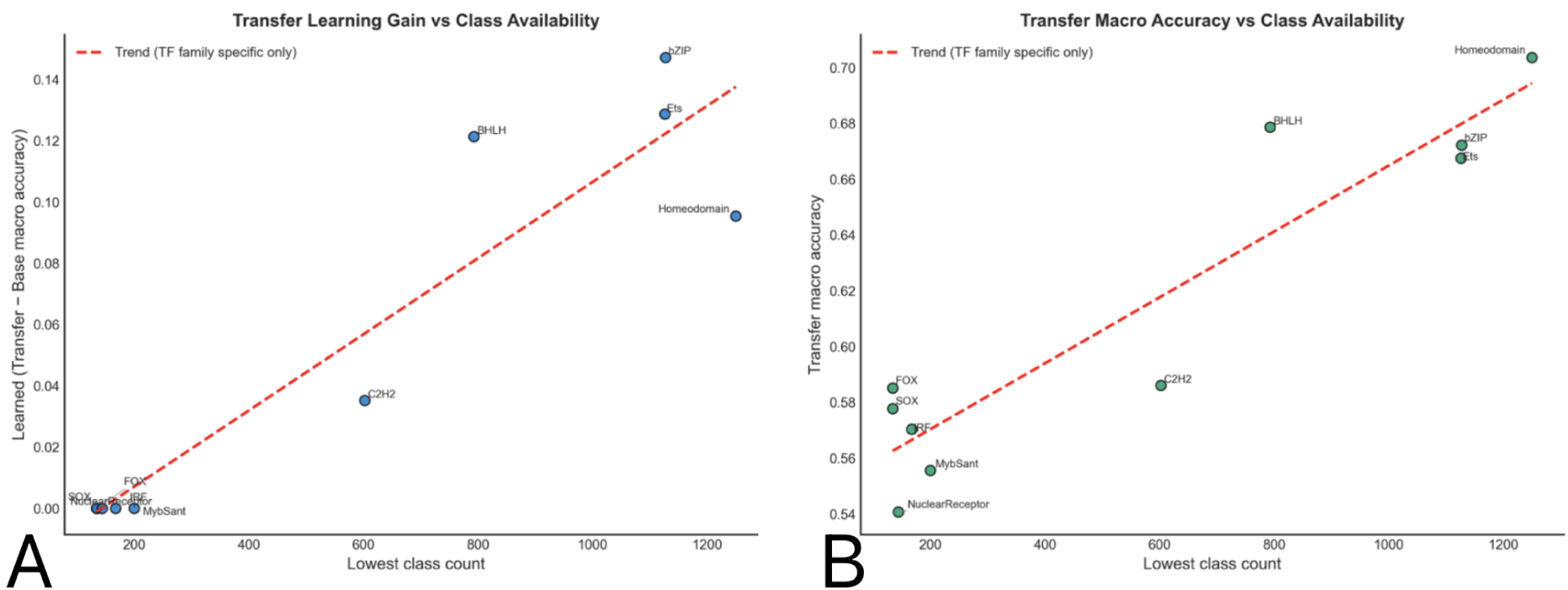
Scatter plots of the performance of transfer learning for SNPeBoT2. A) A scatter plot for select TF families that were used for transfer learning with the data available for training plotted on the x-axis and the learning rate (transfer model performance - original model performance) plotted along the y axis. B) Macro Averaged Accuracy (x-axis) of the transfer models for each of the selected TF families plotted against the data availability (y-axis).

A positive relationship was observed between data availability and performance: TF families with larger fine-tuning datasets achieved higher macro-averaged accuracies and greater improvements over the general model, consistent with larger family-specific datasets enabling more effective adaptation to TF family-specific binding characteristics. Although transfer learning consistently improved over the general model, accuracies remained below those achieved by SNPeBoT2 trained directly on ChIP-seq data, most likely due to the limited size of family-specific transfer datasets. The observed trend suggests that further increases in dataset size would yield additional performance gains.

These results confirm that SNPeBoT2 can be successfully adapted via transfer learning for TF family-specific prediction, though performance gains are strongly dependent on data availability. A transfer learning script with usage documentation is provided in the GitHub repository for users wishing to fine-tune the general model.

### 2) Association Prediction

A total of 198 regulatory SNPs representing 6 TFs from 5 TF families were submitted for association evaluation. The ontological comparison of predicted to known terms found an exact match within the list of predictions for 27 rsIDs. When broadening the comparison to include the ontological hierarchy of the known term 38 matches were found. This low number of matches often did not reflect the biological relevance of predicted terms to known associations and at times missed even exact matches due to slight differences in term annotation. For this reason various large language models were applied to score the relationship. The advantage of these AI tools is that they can be more nuanced in their approach than strict ontological lookups and are much quicker than manual literature reviews. Of the 158 cases where no ontological relationship could be established between predicted and known disease terms, ChatGPT, Claude, Gemini, and DeepSeek scored 25, 21, 21,and 23 cases respectively at a relationship score at or above 90 out of 100. These represent those cases where a direct match exists but remains hidden to our implemented ontological lookup. When considering only these highest scores in addition to the hierarchical ontological matches that puts the detected association rate at 32%. By reducing the threshold of LLM determined relationship score to include the detection of biologically relevant and indirect matches can be recorded. At a score of 60 or above ChatGPT, Claude, Gemini, and DeepSeek placed 53%, 43%, 42%,and 36% of cases respectively.

The strength of the SNPeBoT2 pipeline lies in the fact that it is able to provide the user with a molecular basis for the already known rsID-disease association, this being the predicted TF binding perturbation. The disease association framework is intended to provide the user with a tool whereupon they may apply their a priori knowledge to confirm the relevance of any predicted TF binding alteration to known disease etiology. Any submitted rsID that passes through the SNPeBoT2 prediction pipeline and yields a disease relevant associated term is therefore indicative of the tested TF-ASB as being clinically significant to the target disease.

Example Usage:

To demonstrate the full SNPeBoT2 pipeline, 10 SPI1 ASBs (case and control) were selected at random (Supplementary Figure 12). Of these, 9 received a positive perturbation prediction and 8 achieved a completeness score of 4 with 1 receiving a score of 3. In total 407 terms were predicted by SNPeBoT2 across all 9 rsIDs. A screenshot of enrichment results for rs3813308 is displayed in Figure 4A. Manual research into predicted-known term relationships found significant matches for 4 cases with 2 rsID enriched terms not displaying any apparent relationship to disease terms they are known to associate with (Figure 4B).

**Figure 4:**
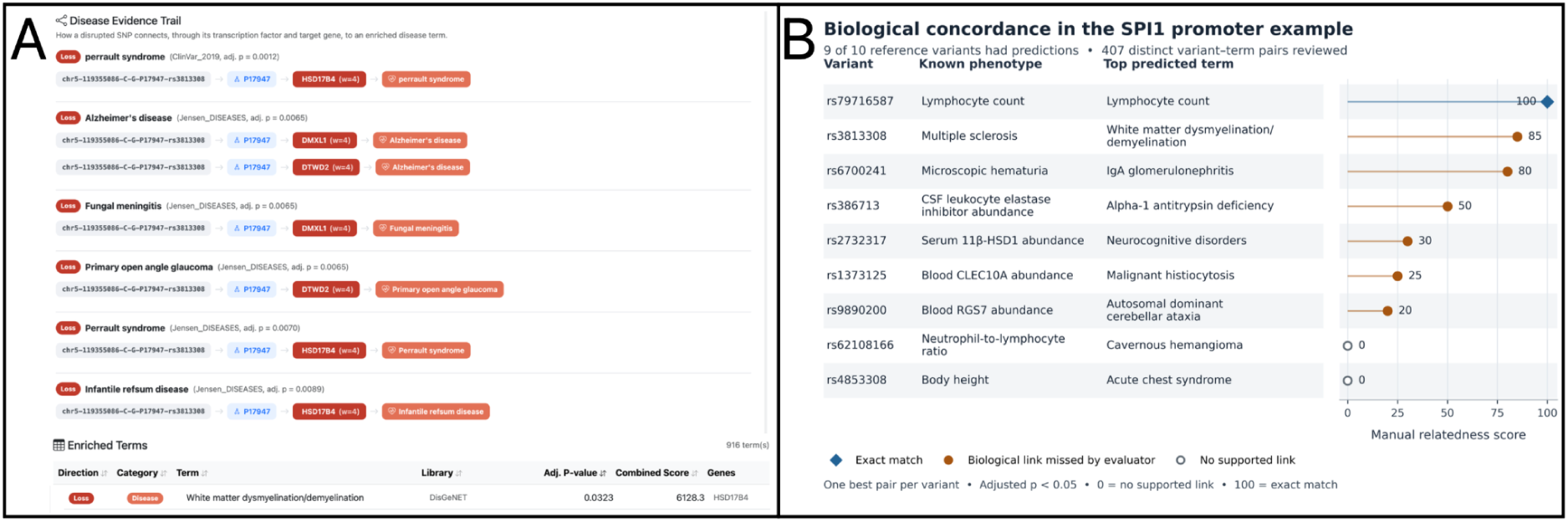
Example of results and their interpretation. A) Screenshot of the enrichment result screen run for SPI1 at rs3813308. At the top of the page the most enriched terms will be displayed followed by a table containing all terms along with information on the predicted effect direction, the category of the predicted term, the term predicted and its source library, the adjusted p-value of and raw enrichment score, and finally the genes affected by the perturbation. B) Biological concordance in the SPI1 case study. The association pipeline returned predictions for 9 of 10 reference variants. Among 407 distinct variant–term pairs with adjusted enrichment P < 0.05 (for individual rsID enriched term count see S. Figure 12), the figure shows the highest-scoring pair for each covered variant. Manual relatedness scores range from 0 (no supported relationship) to 100 (exact match). Criteria for score assignment was 100 for identity, 80–85 for hallmark pathology or a characteristic manifestation, 50 for shared molecular function, 20–30 for indirect evidence, and 0 when no specific link was found. For zero-score ties, the table shows the term with the smallest adjusted p-value. For ties at zero, the term with the smallest adjusted P value is shown. The ontology evaluation recovered lymphocyte count, while manual review identified two strong relationships it missed: white-matter demyelination in multiple sclerosis and microscopic hematuria as a manifestation of IgA glomerulonephritis. Scores describe term relatedness in this illustrative run. Their scale has no probabilistic interpretation. Source for relevance assignment are as follows: [rs3813308 (Lucchinetti et al., 2000), rs6700241 (Sevillano et al., 2017), rs386713 (van Pel et al., 2006), rs2732317 (Yau et al., 2015), rs1373125 (Bigenwald et al., 2025; Heger et al., 2018), rs9890200 (Aguado et al., 2016; J.-H. Zhang et al., 2011)]

The absence of predicted-known term relationships for two low scoring rsIDs does not necessarily indicate false positives; rather, these candidates may represent TF binding modifiers that detect previously unclassified SNP-disease associations. However, it is when SNPeBoT2 results are interpreted with a priori knowledge of rsID-term associations that it offers the most actionable information. By interpreting the enriched terms through the lens of a target disease the regulatory mechanism underpinning its GWAS associations may be detected. Furthermore, by detecting effects in disease relevant yet ontological unrelated terms SNPeBoT2 is capable of connecting regulatory SNPs to a disease by way of intermediary pathways offering further insight into the target disease’s etiology. These SNPs therefore constitute high-priority targets for future functional validation.

## Conclusion

In this project we designed SNPeBoT2, a framework available as both a web server and standalone software package for the prediction of ASB events and the prioritization of disease-associated SNP–TF interactions. By leveraging statistical potential scores derived from ModCRElib, SNPeBoT2 overcomes key limitations of previous approaches and extends ASB prediction beyond TFs for which experimental binding data are available. Furthermore, integration of curated regulatory and disease-association resources enables the interpretation of predicted binding perturbations within a broader biological and disease-related context.

Benchmarking analyses demonstrated that SNPeBoT2 outperformed its predecessor and other commonly used ASB prediction tools in terms of ASB recall while maintaining competitive predictive accuracy. Although this improvement was accompanied by a modest reduction in overall accuracy, the increase in sensitivity substantially expands the number of biologically relevant ASB events that can be identified. More importantly, SNPeBoT2 maintains comparable predictive performance when applied to TFs lacking PBM data, thereby overcoming a major limitation of SNPeBoT. Unlike PBM-dependent approaches and PWM-based tools such as atSNP and MotifbreakR, SNPeBoT2 can be applied to TFs for which only structural information is available. This capability is particularly valuable given the rapid expansion of protein structural resources generated through modern computational methods, which increasingly outpace the availability of experimentally derived binding data.

We further demonstrate that the predictive performance of SNPeBoT2 can be enhanced through transfer learning. Fine-tuning the model on TF family-specific datasets consistently improved performance relative to the general model and enabled the generation of specialized predictors tailored to individual TF families. While the magnitude of these improvements was strongly dependent on the amount of data available for transfer learning, the observed trends indicate that larger family-specific datasets are likely to yield further gains in predictive accuracy. In addition, transfer learning provides a mechanism for adapting SNPeBoT2 to alternative experimental data sources, increasing its flexibility and allowing users to customize the model for specific applications.

Beyond ASB prediction, SNPeBoT2 incorporates a disease-association pipeline designed to evaluate the potential downstream consequences of TF binding perturbations. This framework integrates multiple experimentally supported and curated resources to connect predicted ASB events with regulatory targets and disease-associated genes. Evaluation of the predictive components of the pipeline demonstrated that positive ASB and regulatory predictions can be interpreted with a high degree of confidence. Consequently, the disease-association pipeline serves as an effective prioritization tool, enabling users to focus on the most biologically relevant variants within large regulatory variant datasets.

Taken together, these results demonstrate that SNPeBoT2 successfully extends the functionality and applicability of its predecessor while maintaining robust predictive performance. The framework provides accurate and broadly applicable ASB prediction, supports TF family-specific model specialization through transfer learning, and offers an integrated approach for prioritizing disease-relevant regulatory variants. Through the combination of an accessible web interface and a scalable standalone implementation, SNPeBoT2 is designed to support both individual hypothesis-driven investigations and large-scale genomic analyses, providing a practical resource for the study of TF binding perturbations and their potential contributions to human disease.

## Acknowledgements

The work was supported by Grant PID2023-150068OB-I00, funded by MICIUN/AEI/10.13039/501100011033 and by “ERDF A way of making Europe”, and “Unidad de Excelencia María de Maeztu” (ref: CEX2018-000792-M). Additional support was provided through an FPU scholarship (ref: FPU22/02303) and an SGR from the Generalitat de Catalunya (ref: 4413015318-J.SELENT/SGR-22).

During the preparation of this work, the authors used Gemini for the purposes of revising and editing text as well as figure 1 and figure 4B. After using this tool, the authors reviewed and edited the content as needed and take full responsibility for the content of the publication.

## Supplementary Figure Legends

S. Figure 1:

A depiction of the effect that a SNP can have on Transcription factor binding. A SNP (bottom) is depicted as resulting in gain of transcription factor binding (left) and loss of binding (right).

S. Figure 2:

A screenshot of the Home Screen of the SNPeBoT website.

S. Figure 3:

An outline of the structure of the SNPeBoT predictor. A) ASB events are taken from experimental data and combined with B) PBM Escore data of a subset of possible TFs. C) the data is combined in order to create input features for D) a CNN that will predict if the SNP from the ASB data will result in gain, loss or no change to the binding of the selected TF.

S. Figure 4:

A screenshot of the ModCRE Home Screen.

S. Figure 5:

A figure depicting how ModCRElib can be applied to ASB data. A) ASB data is used for preparation of wildtype and mutant sequences. B) Each sequence is put through the ModCRElib pipeline to generate statistical potential profiles. C) Statistical potential score profile comparison between wildtype and mutant sequence for a known ASB event.

S. Figure 6:

A figure of the architecture of the SNPeBoT2 ASB predictor. A) ASB data is used to generate B) statistical potential score profiles for wildtype and mutant sequences. C)The statistical potential scoring profiles are merged and processed for downstream training and prediction. D) The architecture of one of the two identical CNNs predicting the class of the input.

S. Figure 7:

A representation of the SNPeBoT2 general model architecture.

S. Figure 8:

Performance of the SNPeBoT2 ASB predictor on various different benchmarks. a) a scatterplot showing macro averaged 3 class prediction accuracy on the x axis and the ASB recall rate on the y axis. Plotted are the performances of the Benchmarking tools as shown in the SNPeBoT paper and SNPeBot itself at several different thresholds. To compare, the performance of SNPeBoT2 is plotted as well. C) A normalized confusion matrix of the predictive performance of SNPeBoT2 on the test data from the SNPeBoT paper. This data had PBM E-scores associated with every TF tested. B) a normalized confusion matrix of SNPeBoT2 predictive performance on test data that did not have PBM data associated with any TF included in the dataset.

S. Figure 9:

Scatter plots of the performance of transfer learning for SNPeBoT2. A) A scatter plot for select TF families that were used for transfer learning with the data available for training plotted on the x-axis and the learning rate (transfer model performance - original model performance) plotted along the y axis. B) Macro Averaged Accuracy (x-axis) of the transfer models for each of the selected TF families plotted against the data availability (y-axis).

S. Figure 10:

A diagram of the workflow of the Disease-SNP association relevance filter. The various steps are 1) a SNP is a binding site of a target TF which 2) is predicted by SNPeBoT2 to see binding perturbations due to that SNP. 3) TFLink selects which genes in the SNPs proximity are known targets of the TF in question and 4) the ABC model predicts that the site of the SNP is a regulator of those genes. Finally DISGENET 5) provides information on which gene has diseases associated with it when it experiences altered expression.

S. Figure 11:

Binary classification analysis of the regulator prediction from the ABC model. A confusion matrix of expected and observed predictions. A barplot of the performance metrics of the tested prediction as well a prediction breakdown showing the recall rate for positive and negative cases of regulators.

S. Figure 12:

Pipeline progression in the SPI1 promoter example. Nine of ten variants produced association and disease enrichment outputs. The pipeline predicted no change for rs1518111, which had no downstream output. Bars show the number of distinct disease terms in each enrichment summary at adjusted P < 0.05 (for a full list of significant terms please download the Supplementary_Files.tar.gz folder in the AI Association evaluation and Supplementary Files section and view FullEnrichmentResults). Maximum completeness scores were taken across the available association records for each variant.

S. Figure 13:

Pearson Correlation Heatmap of predicted to known disease terms relevance scores by ChatGPT, Claude, Gemini, and DeepSeek.

S. Figure 14:

Pairplot grid of assigned relevance scores for each rsID.

S. Figure 15:

Boxplots of score distribution and binned bar plots of rsID counts per 10 point bin. Plots show distribution of scores assigned by A) ChatGPT, B) DeepSeek, C) Claude, D) Gemini.

S. Table 1:

The two scripts and their mandatory arguments that must be run to complete the full SNPeBoT2 pipeline. TF ID = identifier for the transcription factor (preferably uniprot ID).JobName = user specified identifier for the job run. SNP input = rsid, file containing rsids (1 per line), or SNP sequence input format as specified on web. 3D model = model of the TF-DNA interaction. PDB ID = if known the PDB id of the template used for the model (enter “general” if not known). SNP input type = “rsid” if single rsid supplied, “file” if file of rsids, “general” if SNP sequence format input file. Chromosome = chromosome SNP is located on “chr13, chrX” etc.. Effect prediction = effect predicted by SNPeBoT2 (gain, loss, none). Position of SNP = genome coordinate position of SNP. Genome assembly = Genome assembly of the position information (hg38, hg19). SNP ID = unique ID assigned to the SNP prediction by Predict_SNP_effect.sh.

## References

Abramov, S., Boytsov, A., Bykova, D., Penzar, D. D., Yevshin, I., Kolmykov, S. K., Fridman, M. V., Favorov, A. V., Vorontsov, I. E., Baulin, E., Kolpakov, F., Makeev, V. J., & Kulakovskiy, I. V. (2021). Landscape of allele-specific transcription factor binding in the human genome. Nature Communications, 12(1), 2751. 10.1038/s41467-021-23007-0

Abramson, J., Adler, J., Dunger, J., Evans, R., Green, T., Pritzel, A., Ronneberger, O., Willmore, L., Ballard, A. J., Bambrick, J., Bodenstein, S. W., Evans, D. A., Hung, C.-C., O’Neill, M., Reiman, D., Tunyasuvunakool, K., Wu, Z., Žemgulytė, A., Arvaniti, E., … Jumper, J. M. (2024). Accurate structure prediction of biomolecular interactions with AlphaFold 3. Nature, 630(8016), 493–500. 10.1038/s41586-024-07487-w

Aguado, C., Orlandi, C., Fajardo-Serrano, A., Gil-Minguez, M., Martemyanov, K. A., & Luján, R. (2016). Cellular and Subcellular Localization of the RGS7/Gβ5/R7BP Complex in the Cerebellar Cortex. Frontiers in Neuroanatomy, 10, 114. 10.3389/fnana.2016.00114

Akdel, M., Pires, D. E. V., Pardo, E. P., Jänes, J., Zalevsky, A. O., Mészáros, B., Bryant, P., Good, L. L., Laskowski, R. A., Pozzati, G., Shenoy, A., Zhu, W., Kundrotas, P., Serra, V. R., Rodrigues, C. H. M., Dunham, A. S., Burke, D., Borkakoti, N., Velankar, S., … Beltrao, P. (2022). A structural biology community assessment of AlphaFold2 applications. Nature Structural & Molecular Biology, 29(11), 1056–1067. 10.1038/s41594-022-00849-w

Anthropic. (2026). Claude [Large language model]. https://claude.ai

Ashburner, M., Ball, C. A., Blake, J. A., Botstein, D., Butler, H., Cherry, J. M., Davis, A. P., Dolinski, K., Dwight, S. S., Eppig, J. T., Harris, M. A., Hill, D. P., Issel-Tarver, L., Kasarskis, A., Lewis, S., Matese, J. C., Richardson, J. E., Ringwald, M., Rubin, G. M., & Sherlock, G. (2000). Gene Ontology: Tool for the unification of biology. Nature Genetics, 25(1), 25–29. 10.1038/75556

Bigenwald, C., Roos-Weil, D., Pagès, A., Hélias-Rodzewicz, Z., Copie-Bergman, C., Nashvi, M., Khneisser, P., Parrens, M., Traverse-Glehen, A., Ray-Coquard, I., Ysebaert, L., Marchand, T., Razanamahery, J., Charlotte, F., Neel, A., Damaj, G., Dion, J., Nazal-Traissac, E.-M., Tardy, S., … Emile, J.-F. (2025). Characterization and treatment outcomes of malignant histiocytoses in a retrospective series of 141 cases in France. Blood Advances, 9(10), 2530–2541. 10.1182/bloodadvances.2024015208

Cavalli, M., Pan, G., Nord, H., Wallerman, O., Wallén Arzt, E., Berggren, O., Elvers, I., Eloranta, M.-L., Rönnblom, L., Lindblad Toh, K., & Wadelius, C. (2016). Allele-specific transcription factor binding to common and rare variants associated with disease and gene expression. Human Genetics, 135(5), 485–497. 10.1007/s00439-016-1654-x

Cerezo, M., Sollis, E., Ji, Y., Lewis, E., Abid, A., Bircan, K. O., Hall, P., Hayhurst, J., John, S., Mosaku, A., Ramachandran, S., Foreman, A., Ibrahim, A., McLaughlin, J., Pendlington, Z., Stefancsik, R., Lambert, S. A., McMahon, A., Morales, J., … Harris, L. W. (2025). The NHGRI-EBI GWAS Catalog: Standards for reusability, sustainability and diversity. Nucleic Acids Research, 53(D1), D998–D1005. 10.1093/nar/gkae1070

Chollet, F. & others. (2015). Keras. https://keras.io

Coetzee, S. G., Coetzee, G. A., & Hazelett, D. J. (2015). *motifbreakR*: An R/Bioconductor package for predicting variant effects at transcription factor binding sites. Bioinformatics, 31(23), 3847–3849. 10.1093/bioinformatics/btv470

DeepSeek. (2026). DeepSeek [Large language model]. https://chat.deepseek.com

Engeland, K. (2022). Cell cycle regulation: P53-p21-RB signaling. Cell Death & Differentiation, 29(5), 946–960. 10.1038/s41418-022-00988-z

Fornes, O., Meseguer, A., Aguirre-Plans, J., Gohl, P., Bota, P. M., Molina-Fernández, R., Bonet, J., Chinchilla-Hernandez, A., Pegenaute, F., Gallego, O., Fernandez-Fuentes, N., & Oliva, B. (2024). Structure-based learning to predict and model protein–DNA interactions and transcription-factor co-operativity in *cis*-regulatory elements. NAR Genomics and Bioinformatics, 6(2), lqae068. 10.1093/nargab/lqae068

Gargano, M. A., Matentzoglu, N., Coleman, B., Addo-Lartey, E. B., Anagnostopoulos, A. V., Anderton, J., Avillach, P., Bagley, A. M., Bakštein, E., Balhoff, J. P., Baynam, G., Bello, S. M., Berk, M., Bertram, H., Bishop, S., Blau, H., Bodenstein, D. F., Botas, P., Boztug, K., … Robinson, P. N. (2024). The Human Phenotype Ontology in 2024: Phenotypes around the world. Nucleic Acids Research, 52(D1), D1333–D1346. 10.1093/nar/gkad1005

Gertz, J., Savic, D., Varley, K. E., Partridge, E. C., Safi, A., Jain, P., Cooper, G. M., Reddy, T. E., Crawford, G. E., & Myers, R. M. (2013). Distinct Properties of Cell-Type-Specific and Shared Transcription Factor Binding Sites. Molecular Cell, 52(1), 25–36. 10.1016/j.molcel.2013.08.037

Gohl, P., Fornes, O., Bota, P. M., Meseguer, A., Bonet, J., Molina-Fernández, R., Planas-Iglesias, J., Hernandez, A. C., Gallego, O., Fernandez-Fuentes, N., & Oliva, B. (2026). *ModCRElib: A standalone package to model* cis *-regulatory elements*. Bioinformatics. 10.64898/2026.02.18.701901

Gohl, P., & Oliva, B. (2025). SNPeBoT: A tool for predicting transcription factor allele specific binding. BMC Bioinformatics, 26(1), 81. 10.1186/s12859-025-06094-4

Google. (2026). Gemini [Large language model]. https://gemini.google.com

Heger, L., Balk, S., Lühr, J. J., Heidkamp, G. F., Lehmann, C. H. K., Hatscher, L., Purbojo, A., Hartmann, A., Garcia-Martin, F., Nishimura, S.-I., Cesnjevar, R., Nimmerjahn, F., & Dudziak, D. (2018). CLEC10A Is a Specific Marker for Human CD1c+ Dendritic Cells and Enhances Their Toll-Like Receptor 7/8-Induced Cytokine Secretion. Frontiers in Immunology, 9, 744. 10.3389/fimmu.2018.00744

Hume, M. A., Barrera, L. A., Gisselbrecht, S. S., & Bulyk, M. L. (2015). UniPROBE, update 2015: New tools and content for the online database of protein-binding microarray data on protein–DNA interactions. Nucleic Acids Research, 43(D1), D117–D122. 10.1093/nar/gku1045

Lettice, L. A., Williamson, I., Devenney, P. S., Kilanowski, F., Dorin, J., & Hill, R. E. (2014). Development of five digits is controlled by a bipartite long-range *cis*-regulator. Development, 141(8), 1715–1725. 10.1242/dev.095430

Lin, T.-Y., Goyal, P., Girshick, R., He, K., & Dollar, P. (2017). Focal Loss for Dense Object Detection. 2017 IEEE International Conference on Computer Vision (ICCV), 2999–3007. 10.1109/ICCV.2017.324

Loshchilov, I., & Hutter, F. (2019). Decoupled Weight Decay Regularization. International Conference on Learning Representations (ICLR). https://openreview.net/forum?id=Bkg6RiCqY7

Lucchinetti, C., Br◆ck, W., Parisi, J., Scheithauer, B., Rodriguez, M., & Lassmann, H. (2000). Heterogeneity of multiple sclerosis lesions: Implications for the pathogenesis of demyelination. Annals of Neurology, 47(6), 707–717. https://doi.org/10.1002/1531-8249(200006)47:6%3C707::AID-ANA3%3E3.0.CO;2-Q

Malone, J., Holloway, E., Adamusiak, T., Kapushesky, M., Zheng, J., Kolesnikov, N., Zhukova, A., Brazma, A., & Parkinson, H. (2010). Modeling sample variables with an Experimental Factor Ontology. Bioinformatics, 26(8), 1112–1118. 10.1093/bioinformatics/btq099

Mitra, R., Li, J., Sagendorf, J. M., Jiang, Y., Cohen, A. S., Chiu, T.-P., Glasscock, C. J., & Rohs, R. (2024). Geometric deep learning of protein–DNA binding specificity. Nature Methods, 21(9), 1674–1683. 10.1038/s41592-024-02372-w

Nishizaki, S. S., Ng, N., Dong, S., Porter, R. S., Morterud, C., Williams, C., Asman, C., Switzenberg, J. A., & Boyle, A. P. (2020). Predicting the effects of SNPs on transcription factor binding affinity. Bioinformatics, 36(2), 364–372. 10.1093/bioinformatics/btz612

OpenAI. (2025). ChatGPT [Large language model]. https://chatgpt.com

Ovek Baydar, D., Rauluseviciute, I., Aronsen, D. R., Blanc-Mathieu, R., Bonthuis, I., de Beukelaer, H., Ferenc, K., Jegou, A., Kumar, V., Lemma, R. B., Lucas, J., Pochon, M., Yun, C. M., Ramalingam, V., Deshpande, S. S., Patel, A., Marinov, G. K., Wang, A. T., Aguirre, A., … Mathelier, A. (2026). JASPAR 2026: Expansion of transcription factor binding profiles and integration of deep learning models. Nucleic Acids Research, 54(D1), D184–D193. 10.1093/nar/gkaf1209

Rheinbay, E., Nielsen, M. M., Abascal, F., Wala, J. A., Shapira, O., Tiao, G., Hornshøj, H., Hess, J. M., Juul, R. I., Lin, Z., Feuerbach, L., Sabarinathan, R., Madsen, T., Kim, J., Mularoni, L., Shuai, S., Lanzós, A., Herrmann, C., Maruvka, Y. E., … Von Mering, C. (2020). Analyses of non-coding somatic drivers in 2,658 cancer whole genomes. Nature, 578(7793), 102–111. 10.1038/s41586-020-1965-x

Sevillano, A. M., Gutiérrez, E., Yuste, C., Cavero, T., Mérida, E., Rodríguez, P., García, A., Morales, E., Fernández, C., Martínez, M. A., Moreno, J. A., & Praga, M. (2017). Remission of Hematuria Improves Renal Survival in IgA Nephropathy. Journal of the American Society of Nephrology: JASN, 28(10), 3089–3099. 10.1681/ASN.2017010108

Shen, W.-K., Chen, S.-Y., Gan, Z.-Q., Zhang, Y.-Z., Yue, T., Chen, M.-M., Xue, Y., Hu, H., & Guo, A.-Y. (2023). AnimalTFDB 4.0: A comprehensive animal transcription factor database updated with variation and expression annotations. Nucleic Acids Research, 51(D1), D39–D45. 10.1093/nar/gkac907

Tan, S. Z. K., Puig-Barbe, A., Goutte-Gattat, D., Eastwood, C., Aevermann, B., Avola, A., Balhoff, J. P., Bayindir, I. U., Belfiore, J., Caron, A. R., Fischer, D. S., George, N., Gyori, B. M., Haendel, M. A., Hoyt, C. T., Kir, H., Lubiana, T., Matentzoglu, N., Overton, J. A., … Osumi-Sutherland, D. (2026). The Cell Ontology in the age of single-cell omics. Scientific Data, 13(1), 946. 10.1038/s41597-026-07173-8

van Pel, M., van Os, R., Velders, G. A., Hagoort, H., Heegaard, P. M. H., Lindley, I. J. D., Willemze, R., & Fibbe, W. E. (2006). Serpina1 is a potent inhibitor of IL-8-induced hematopoietic stem cell mobilization. Proceedings of the National Academy of Sciences of the United States of America, 103(5), 1469–1474. 10.1073/pnas.0510192103

Varadi, M., Anyango, S., Deshpande, M., Nair, S., Natassia, C., Yordanova, G., Yuan, D., Stroe, O., Wood, G., Laydon, A., Žídek, A., Green, T., Tunyasuvunakool, K., Petersen, S., Jumper, J., Clancy, E., Green, R., Vora, A., Lutfi, M., … Velankar, S. (2022). AlphaFold Protein Structure Database: Massively expanding the structural coverage of protein-sequence space with high-accuracy models. Nucleic Acids Research, 50(D1), D439–D444. 10.1093/nar/gkab1061

Vasilevsky, N. A., Toro, S., Matentzoglu, N., Flack, J. E., Mullen, K. R., Hegde, H., Gehrke, S., Whetzel, P. L., Shwetar, Y., Harris, N. L., Ngu, M. S., Alyea, G. L., Kane, M. S., Roncaglia, P., Sid, E., Thaxton, C. L., Wood, V., Abraham, R. S., Achatz, M. I., … Haendel, M. A. (2026). Mondo: Integrating disease terminology across communities. GENETICS, 232(4), iyaf215. 10.1093/genetics/iyaf215

Weirauch, M. T., Yang, A., Albu, M., Cote, A. G., Montenegro-Montero, A., Drewe, P., Najafabadi, H. S., Lambert, S. A., Mann, I., Cook, K., Zheng, H., Goity, A., van Bakel, H., Lozano, J.-C., Galli, M., Lewsey, M. G., Huang, E., Mukherjee, T., Chen, X., … Hughes, T. R. (2014). Determination and Inference of Eukaryotic Transcription Factor Sequence Specificity. Cell, 158(6), 1431–1443. 10.1016/j.cell.2014.08.009

wwPDB consortium, Burley, S. K., Berman, H. M., Bhikadiya, C., Bi, C., Chen, L., Costanzo, L. D., Christie, C., Duarte, J. M., Dutta, S., Feng, Z., Ghosh, S., Goodsell, D. S., Green, R. K., Guranovic, V., Guzenko, D., Hudson, B. P., Liang, Y., Lowe, R., … Ioannidis, Y. E. (2019). Protein Data Bank: The single global archive for 3D macromolecular structure data. Nucleic Acids Research, 47(D1), D520–D528. 10.1093/nar/gky949

Yan, J., Qiu, Y., Ribeiro Dos Santos, A. M., Yin, Y., Li, Y. E., Vinckier, N., Nariai, N., Benaglio, P., Raman, A., Li, X., Fan, S., Chiou, J., Chen, F., Frazer, K. A., Gaulton, K. J., Sander, M., Taipale, J., & Ren, B. (2021). Systematic analysis of binding of transcription factors to noncoding variants. Nature, 591(7848), 147–151. 10.1038/s41586-021-03211-0

Yang, Z., Zeng, X., Zhao, Y., & Chen, R. (2023). AlphaFold2 and its applications in the fields of biology and medicine. Signal Transduction and Targeted Therapy, 8(1), 115. 10.1038/s41392-023-01381-z

Yau, J. L. W., Wheelan, N., Noble, J., Walker, B. R., Webster, S. P., Kenyon, C. J., Ludwig, M., & Seckl, J. R. (2015). Intrahippocampal glucocorticoids generated by 11β-HSD1 affect memory in aged mice. Neurobiology of Aging, 36(1), 334–343. 10.1016/j.neurobiolaging.2014.07.007

Zhang, J.-H., Pandey, M., Seigneur, E. M., Panicker, L. M., Koo, L., Schwartz, O. M., Chen, W., Chen, C.-K., & Simonds, W. F. (2011). Knockout of G protein β5 impairs brain development and causes multiple neurologic abnormalities in mice. Journal of Neurochemistry, 119(3), 544–554. 10.1111/j.1471-4159.2011.07457.x

Zhang, Y., Silvernail, I., Lin, Z., & Lin, X. (2025). Interpretable protein-DNA interactions captured by structure-sequence optimization. eLife, 14, RP105565. 10.7554/eLife.105565

Zhou, Z., Ji, Y., Li, W., Dutta, P., Davuluri, R., & Liu, H. (2023). *DNABERT-2: Efficient Foundation Model and Benchmark For Multi-Species Genome* (Version 2). arXiv. 10.48550/ARXIV.2306.15006

Zuo, C., Shin, S., & Keleş, S. (2015). atSNP: Transcription factor binding affinity testing for regulatory SNP detection. Bioinformatics, 31(20), 3353–3355. 10.1093/bioinformatics/btv328

